# Meta-proteome-scale prediction of HLA-DQ presentation identifies candidates for molecular mimicry

**DOI:** 10.64898/2026.12.18.775204

**Authors:** Manal Adda, Sumari Kleynhans, Aalt-Jan van Dijk, Anna Heintz-Buschart

## Abstract

Peptide presentation is central to acquired immunity. A proteome contains hundreds of millions of peptide-length windows, and which of them are presented to CD4+ T cells depends on proteolysis as well as binding. Predicting this across a whole proteome has remained out of reach. Molecular mimicry is one question that needs proteome-wide answers: microbial peptides resembling host ones are common at short match lengths, and resemblance alone does not say which could matter. The question is sharpest at HLA-DQ, strongly associated with autoimmunity and the one with the least data behind it.

We present Modelled Immunopeptidome Mimicry In HLA-DQ (MIMIQ), which screens a whole (meta)proteome for the peptides a given HLA-DQ allotype would display. MIMIQ is built from three models. The first scores excision by endosomal-lysosomal proteolysis and loading onto HLA class II, trained on DR and DP ligands with every DQ peptide excluded; the second scores HLA-DQ presentation under a positive-unlabelled objective that never labels a peptide a non-binder; the third resolves DQ2.5 from DQ8 based on 34 groove residues. Each is trained on different data and usable alone; together they return microbial-host peptide pairs presentable on both sides, each labelled with the host protein’s tolerance status. The processing model reaches held-out ROC-AUC 0.89 and recovers protease preferences it was never shown; the presentation model reaches 0.94 on held-out data, and outperforms both NetMHCIIpan releases on the majority of 27 independent DQ studies while matching MixMHC2pred-2.0.

Applied to 95 million gut microbial proteins, MIMIQ reduces 11.7 billion windows to 1,787 candidate peptides matching 790 human proteins. Matching is not taxon-specific: matches arise in 96% of gut species; of the 790 targets, 104 are tissue-restricted and absent from the thymus. Candidate prioritisation therefore depends on presentation and tolerance, not sequence similarity alone.

**Author summary:** Some autoimmune diseases may begin with molecular mimicry, where the immune system reacts to a microbial peptide that resembles one of our own, and then attacks the host version. The bacteria in our gut are the largest reservoir of non-self peptides in the body, and an obvious place to look for candidates of molecular mimicry. But the resemblance only matters if the immune system ever sees the peptide: first, it has to be cut out of its protein and be presented to immune cells by a molecule called HLA-DQ, which carries the strongest inherited risk for coeliac disease and type 1 diabetes. Testing this in the laboratory is not an option: most gut bacteria have never been grown in culture.

We built MIMIQ, a set of models that predict both steps, and used it to narrow billions of possible fragments to a shortlist of under two thousand. What marks a candidate out is not resemblance but whether the peptide is displayed, and whether the immune system already tolerates the protein it matches. Each model is usable alone, and the screen runs on a proteome of any organism.

## Introduction

T-cell recognition operates on peptides rather than intact proteins, and the MHC molecules an individual carries set the limit on what their T cells can respond to [1]. The same limit sets the boundary of self-tolerance, since the repertoire reaching the periphery is shaped by the self-peptides displayed in the thymus during T-cell development [2]. Autoimmune disease follows when that boundary is crossed.

CD4^+^ T cells recognise their antigens as short peptides displayed on MHC class II molecules at the surface of antigen-presenting cells. Which peptides are displayed depends on two steps: a protein taken into the endosome is cut by cathepsins and related proteases into fragments, and those fragments compete for the binding groove of whichever class II molecule the individual carries. In humans the class II molecules are encoded at three loci, HLA-DR, HLA-DP and HLA-DQ, each a heterodimer of an alpha and a beta chain. At DQ both chains are polymorphic and are inherited together, so the functional unit is the haplotype rather than a single allele. Because the class II loci are among the most polymorphic in the human genome [3], the repertoire presented differs substantially from person to person, and HLA variation is the strongest genetic contribution to risk across autoimmune disease, carried by the class II loci in type 1 diabetes and coeliac disease and by class I in psoriasis and ankylosing spondylitis [4]. In coeliac disease and type 1 diabetes that association is carried by HLA-DQ, and by the DQ2.5 and DQ8 haplotypes in particular [5, 6].

One proposed mechanism in autoimmune disease is molecular mimicry: a microbial peptide resembling a human one primes a T-cell response that later turns on the host protein it resembles [7]. Testing the idea at scale means asking which resemblances could actually be shown to a T cell, and that means screening whole proteomes for the peptides a given class II molecule would present. There is at present no practical way to do so. A proteome tiles into hundreds of millions of peptide-length windows, and there is no viable solution to scoring all of them for presentation. Resemblance alone does not narrow down sufficiently: no human protein is free of bacterial pentapeptide or hexapeptide motifs [8], and there is no accepted way to tell which matches could matter.

A screen of this kind also cannot be run experimentally. Identifying presented peptides by elution of peptide–MHC complexes followed by mass spectrometry requires immunoaffinity capture from a defined biological sample [9], so the organism supplying the antigen has to be available in culture, which excludes any that has never been grown, and most of the microbial sequence space comes from organisms that have not. Where culture is possible, the number of windows to be assayed remains far beyond what any experiment can cover.

Computational searches for mimicry have mostly relied on sequence similarity. Wucherpfennig and Strominger searched for viral and bacterial peptides matching a myelin basic protein epitope using a motif that encoded the residues a T-cell receptor contacts rather than an alignment; of 129 candidates, eight activated patient-derived T-cell clones, and only one of those would have been found by alignment [10]. The receptor does not read a linear string: a peptide sits in a groove with some positions buried as anchors and others exposed, so a similarity score that ignores which residues the receptor can reach measures sequence identity rather than the potential for cross-recognition.

Other proteome-scale screens have been seeded by a single host epitope [11], or have required presentability on both the microbial and the host side, across a few hundred curated peptides rather than a proteome and with the host restricted to HLA-DR [12]. Bremel and Homan compared the human proteome against 67 commensal and 28 pathogen species using five-residue receptor-contact patterns, found that 65.3% of human motifs occur in both sets, and argued from that overlap that central tolerance cannot be what distinguishes self from non-self [13]. That matters for what counts as a candidate. T cells reactive to self-peptides displayed in the thymus are deleted or diverted, so a peptide that resembles something the thymus displays resembles something T cells have already been selected against. Treating all human targets alike discards that distinction.

Existing tools cover parts of this pathway rather than the whole of it. Cleavage and presentation are predicted separately, and none takes a proteome as input and returns the peptides a given class II molecule would display. Any such screen must also be built for a particular molecule, and the locus carrying the autoimmune association has the least data behind it: in SysteMHC Atlas v2.0, DR and DP together contribute 294,368 unique eluted peptides against 42,381 for DQ, spread unevenly across DQ allotypes [14].

That imbalance shows in the performance of existing predictors. NetMHCIIpan-4.3 spans 142 class II molecules trained on 675,364 eluted ligands with concurrent motif deconvolution [15], and MixMHC2pred predicts binding motifs for any class II allele from its chain sequences, having defined motifs for 88 class II alleles across four species from 627,013 eluted ligands [16]. Independent benchmarking nonetheless puts NetMHCIIpan-4.1 at AUC 0.89 on HLA-DQ against 0.96 on HLA-DR, albeit on a test set whose DQ side comprises a single allotype [17], and the tools’ authors attribute the shortfall to the quantity and quality of available DQ data rather than to DQ biology, arguing that modelling DQ is a task of equal complexity to modelling DR [18]. In any case, these tools are also built for scoring a defined set of candidate peptides rather than screening exhaustively.

The predictors are trained on peptides eluted from MHC molecules and identified by mass spectrometry, which incurs a second problem: Elution identifies peptides that were detected; absence says nothing about whether a peptide fails to bind or was simply missed. Mass spectrometry misses systematically: low-abundance sequences, and cysteine-containing ones that react before alkylation and so carry modifications absent from the database search. Training on mass-spectrometry derived negatives introduces a bias against peptides that are less likely to be detected instead of peptides that are not bound. That bias falls hardest on a screen aimed at uncharacterised sequence, where every peptide never previously observed would be ranked down for exactly that reason.

Before a peptide can be presented it must be cut out of its source protein, and for class II this is barely modelled. For class I, proteasomal cleavage predictors have been available for two decades [19] [20]. NetCleave, the one tool addressing both classes, reports an AUC of 0.66 for class II against 0.91 for class I [21]. The authors expected this gap because of the diversity of the cathepsins and because a class II peptide’s termini extend outside the groove and are therefore under little constraint.

Here we present MIMIQ (Modelled Immunopeptidome Mimicry In HLA-DQ), which contains three prediction models, together with a screen performed using these tools. The first model scores whether a peptide window would be cut out by endosomal-lysosomal proteolysis and loaded onto MHC class II, trained on DR and DP eluted ligands with every DQ peptide excluded. The second scores HLA-DQ presentation under a positive-unlabelled objective that never labels any peptide a non-binder. The third resolves DQ2.5 from DQ8 by conditioning on the 34 residues lining the binding groove. Together they cover the pathway end to end, from a protein sequence to the peptides a named allotype would display; they are trained on disjoint data and each of the three models is released as a standalone model. Applied to a source (microbial) proteome and a host proteome, MIMIQ returns the peptide pairs presentable on both sides, and where the host is human each pair is annotated by the tolerance status of its target. We demonstrate it on UHGP-100, a catalogue of 95 million proteins from gut microbial genomes, the largest reservoir of non-self protein a person carries.

## Materials and methods

MIMIQ is built from three models trained on disjoint data, each usable on its own: a processing model that scores excision and loading onto class II, a pan-DQ presentation model, and an allotype-resolved model that separates DQ2.5 from DQ8 by conditioning on the groove.

### Positive-unlabelled learning framework

Positive examples in all three models were identified by mass spectrometry, which systematically misses low-abundance and cysteine-containing peptides. A peptide absent from an elution dataset may therefore have been missed rather than be a true non-binder, and treating every absent peptide as a confirmed negative would teach the model detection bias in place of binding biology. That bias works directly against a screen aimed at finding uncharacterised sequences.

The same negative generation procedure is used for all three models. Only the two presentation models treat the resulting set as unlabelled rather than as confirmed negatives, so the positive-unlabelled framework is set out once here and each of those sections states how it is applied.

We frame this as a positive-unlabelled (PU) learning problem [22]. We observe which peptides were detected (*s* = 1 means detected; *s* = 0 means undetected, not confirmed negative). Detection implies presentation, but not the other way around. The model is trained on a set of confirmed positives *P* and an unlabelled set *U* containing an unknown mixture of true positives and true negatives, with the fraction of true positives in *U* denoted *π*:

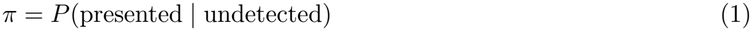

### Training objective

We use the non-negative PU risk estimator of Kiryo et al. [23]. Given the sigmoid loss *ℓ*(*z*) = *σ*(*−z*), where *σ*(*x*) = 1*/*(1 + *e^−x^*) and *z* is the logit the model assigns to a peptide, with larger *z* indicating a peptide predicted to be presented, three empirical risks are defined:

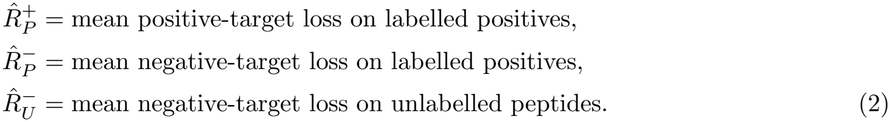

The standard PU risk 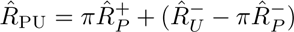 can become negative when the model has enough capacity, causing it to memorise the positives. The non-negative correction clips this:

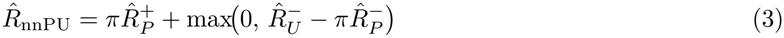

Importantly, this objective never labels any specific peptide as a non-binder. Instead, it estimates the negative-class risk from the unlabelled population, correcting for its expected positive component using the class prior *π*. From a screening perspective, this avoids treating all uncharacterised peptides as confirmed non-binders.

### Class prior *π*

We estimated the fraction of true positives in the unlabelled set with a spy approach, adapting the approach of Liu et al. [22], who use hidden positives to select reliable negatives, to prior estimation instead [24]: 15% of confirmed positives were secretly moved into the unlabelled set, a preliminary model was trained, and the score distribution of these “spies” was used to estimate how many unlabelled examples score like positives. Setting the threshold at the 10th percentile of spy scores gave *π̂* = 0.131. We trained the final model at *π* = 0.08 rather than the estimated value of 0.131. This value was selected by sweeping *π* over {0.05, 0.08, 0.11, 0.15, 0.19*}* and choosing the value that maximised the Lee–Liu criterion on the validation set – a model-selection score for positive-unlabelled problems that needs no labelled negatives [25]. *π* = 0.08 consistently outperformed both lower and higher values. It lies below the spy estimate, which means the model is slightly conservative i.e. less likely to call uncertain peptides positive. We consider this a sensible bias for a screen where false positives have experimental cost.

### Model selection

The standard precision-recall metric cannot be used here because precision can only be calculated by assuming every unlabelled peptide is a confirmed negative. We instead selected checkpoints using the same Lee–Liu criterion, which measures a combination of recall and positive-prediction rate using only confirmed positives and unlabelled examples:

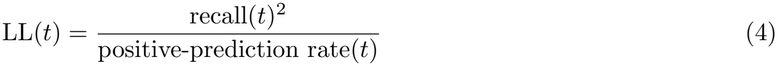

Here t is the score threshold at which the model is evaluated, so recall(t) and positive-rate(t) are the recall and the positive-prediction rate obtained when every peptide scoring above t is called positive. The criterion is maximised over t. In practice this selects models that are sensitive to confirmed ligands while remaining selective, preferring fewer, higher-confidence positive calls over a high-recall, low-precision strategy that would overwhelm downstream experimental validation.

### Antigen processing model

The first of the three models scores whether a peptide would be excised from its source protein and loaded onto MHC class II molecules at all, independently of which allotype might then present it. It is trained on DR and DP eluted ligands with every DQ peptide removed, so it carries no allotype information and can be placed ahead of any class II predictor.

#### Training data

Before a peptide can be presented by any MHC class II molecule, it must first be cut out of its source protein by enzymes in the endosome. We trained a model to capture this processing step independently of HLA-DQ binding, using HLA-DR and HLA-DP eluted ligands from SysteMHC Atlas v2.0 [14] as positive examples (66 allele libraries, 294,368 unique peptides, reduced to 264,982 after removing any that also appear in the HLA-DQ set). Peptides eluted from DR or DP molecules have demonstrably survived endosomal-lysosomal proteolysis and class II loading, but tell us nothing specific about the DQ groove, making them a clean source of processing signal without leaking information about the downstream task.

#### Unlabelled peptides

We generated unlabelled (rather than negative) peptides from the same source proteins as the positives. For each protein, known ligand regions were extended by two flanking residues and masked out; candidate peptides of 13–25 residues were then sampled from the remaining unmasked segments (Fig 1). This procedure yielded 241,306 unlabelled peptides for the processing model. We did not shuffle residues since they will be recognised as unnatural, which would let a classifier separate classes based on sequence naturalness rather than processing or binding. Unlabelled peptide lengths were drawn to match the length distribution of the positive set to avoid giving the model a trivial length-based shortcut.

**Fig 1.**
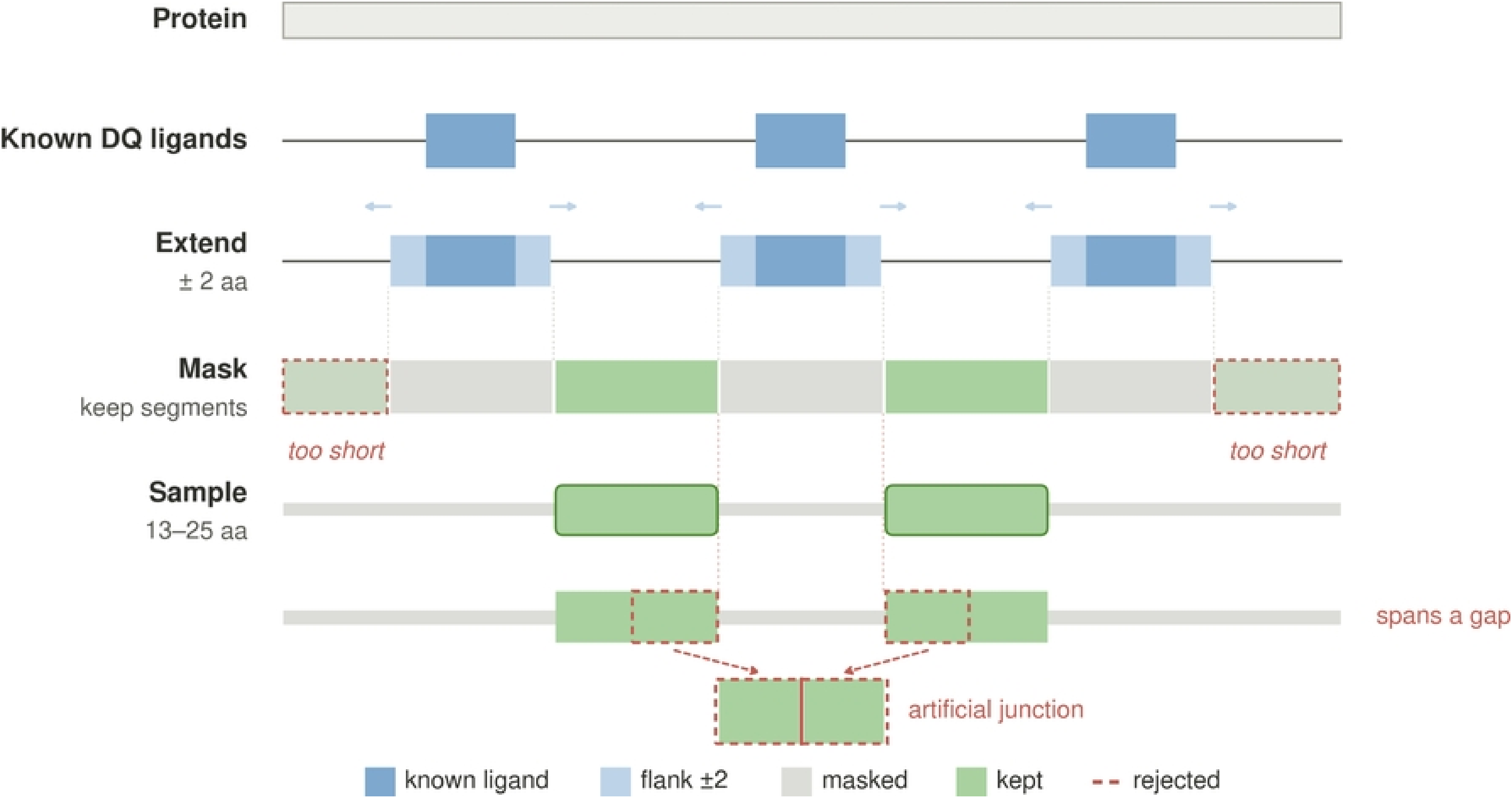
Construction of the unlabelled peptide set. Rows share the coordinates of a single source protein (top). Within it, experimentally confirmed HLA-DQ ligands (blue) are extended by two residues at each terminus (light blue) and masked (grey), partitioning the remaining sequence into retained segments (green); segments shorter than the minimum peptide length are discarded. Unlabelled peptides of 13–25 residues are drawn as contiguous subsequences of a single retained segment. Draws spanning a masked interval are rejected: splicing the regions flanking a ligand creates a junction absent from the protein.

#### Features

Each peptide was described by 1,397 features capturing the sequence context around both cleavage sites. Residue positions follow the standard protease subsite convention (P6–P1 on the N-terminal side, P1*^′^*–P6*^′^* on the C-terminal side), giving four blocks of six positions across two termini. Features include: one-hot encodings of each residue at each position (504 features, with an extra category for positions outside the protein boundary); a joint encoding of the two residues spanning each scissile bond (800 features – necessary because protease cleavage often depends on the pair together, not on either residue alone); three physicochemical properties per position – hydropathy, charge, and side-chain volume (72 features); peptide length (1); and overall amino acid composition (20). The three physicochemical properties were each implemented as a fixed per-residue lookup table rather than computed by an external package. Hydropathy uses the published Kyte–Doolittle scale [26] and amino-acid residue volumes in solution from Zamyatnin [27]; both were divided by the maximum of its own scale. Charge is assigned at neutral pH: *−*1 for aspartate and glutamate, +1 for lysine and arginine and 0.1 for histidine, its approximate protonated fraction at pH 7.

#### Classifier

We used the histogram-based gradient-boosted decision tree classifier implemented in scikit-learn 1.6.1 (sklearn.ensemble.HistGradientBoostingClassifier), with up to 400 boosting rounds, a learning rate of 0.1, up to 63 leaves per tree, and early stopping after 20 rounds without improvement (Fig 2A). We chose gradient boosting rather than a neural network for this stage for two reasons. Practically, the processing model must score billions of peptide windows, and a gradient-boosted classifier is orders of magnitude faster at inference than a neural network. Methodologically, the feature set is entirely tabular and one-hot encoded; this is a domain where tree-based methods match or outperform neural networks on medium-sized benchmarks while requiring substantially less tuning [28].

**Fig 2.**
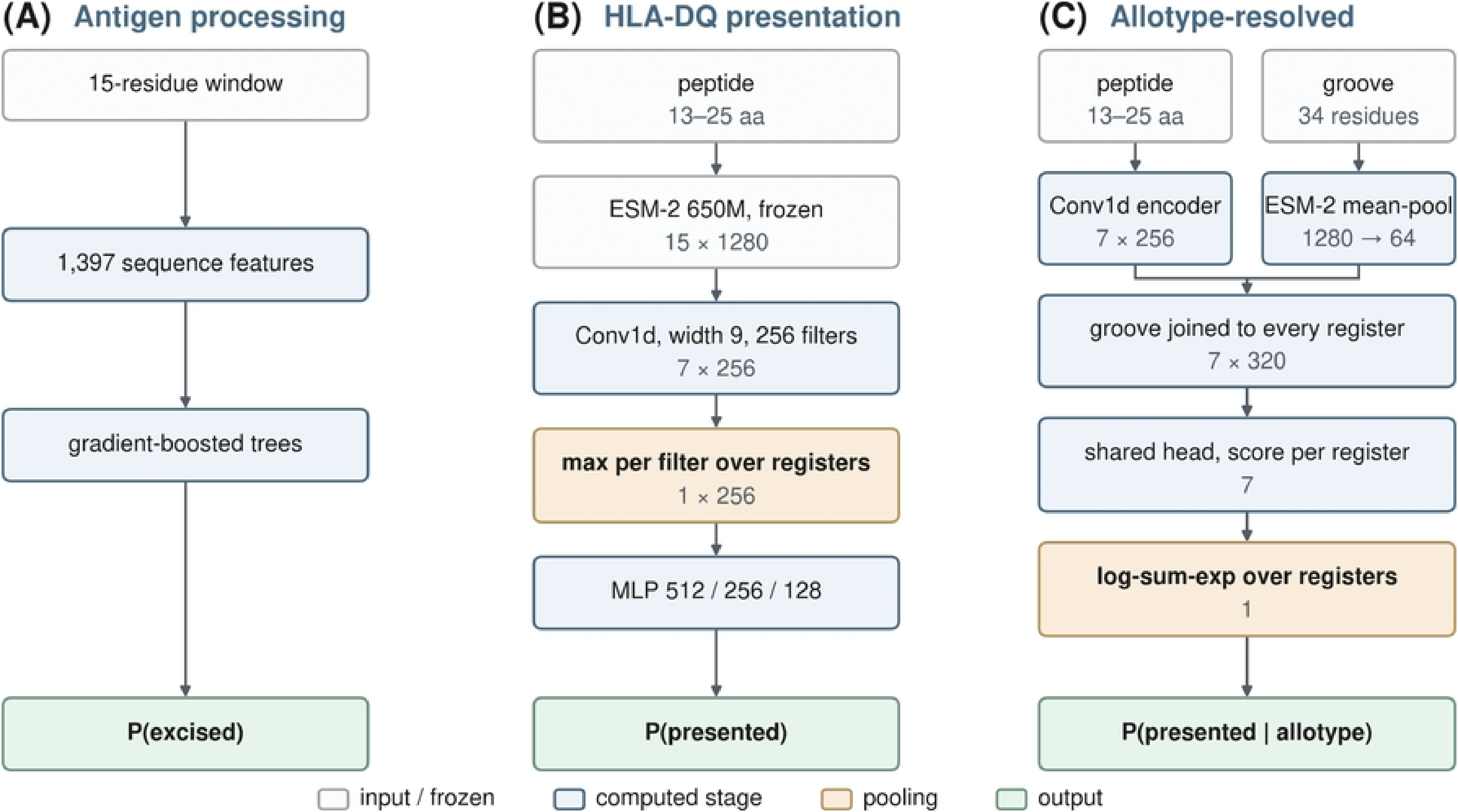
The three models of MIMIQ. (A) The antigen processing model scores a 15-residue window for excision and loading from 1,397 sequence features, using gradient-boosted trees. (B) The HLA-DQ presentation model scores a peptide for display: per-residue ESM-2 embeddings pass to a one-dimensional convolution of width nine, one position per candidate binding register, and the maximum across registers is taken independently for each of the 256 filters, so no single register is selected and no binding core is predicted. (C) The allotype-resolved model conditions on the DQA1–DQB1 pair, encoded as the residues at its 34 groove-lining positions: the groove vector joins every register before pooling, a shared head scores each register, and a log-sum-exp over registers gives one score per peptide. The ESM-2 encoder is frozen in (B); the convolutional encoder in (C) is trained from scratch and shares no weights with it. The grey numbers under each block give its output dimensions, for a 15-residue peptide: a nine-residue window can start at seven positions within it, hence seven registers.

### HLA-DQ presentation model

The second model scores whether HLA-DQ would present a peptide that has survived processing, without distinguishing one DQ allotype from another. It is trained on HLA-DQ eluted ligands under the positive-unlabelled objective (Equation 3), so no peptide is ever labelled a non-binder.

#### Training data

Positive training peptides were HLA-DQ eluted ligands from SysteMHC Atlas v2.0 [14] – 73 DQA1–DQB1 allele libraries, 160,563 peptide-spectrum matches, reduced to 42,381 unique peptides from 5,774 human source proteins after filtering to 13–25 residues. These peptides were eluted from HLA-DQ complexes isolated from cell lysates and identified by mass spectrometry, so they represent confirmed presentation rather than in vitro binding. Coverage is uneven across allotypes: the median allotype contributes 270 ligands, ranging from 1 to 4,189. The unlabelled set was built from those same 5,774 source proteins by the same masking procedure used for the processing model, yielding 186,243 unlabelled peptides (Fig 1). These were split 70/15/15 into training, validation and testing.

#### Peptide representation

We chose to represent peptides using per-residue embeddings from ESM-2 [29] rather than hand-crafted sequence features for several reasons. Unlike position-specific encodings, protein language model embeddings capture contextual information - the representation of a residue depends on its neighbours - which is directly relevant to peptide–groove interactions where binding depends on the overall shape of the sequence rather than individual positions in isolation; a transformer representation pretrained on protein sequence has previously been shown to improve MHC class II binding and presentation prediction over NetMHCIIpan-3.2 and -4.0 [30]. We used the 650M-parameter ESM-2 model (esm2_t33_650M_UR50D) as a balance between representational capacity and computational cost. Per-residue states were extracted for real residues only, excluding special tokens, and stored as compressed 16-bit arrays zero-padded to the maximum length of 25 residues. The encoder weights were kept frozen throughout training, as adjusting a 650-million-parameter model with 42,381 peptides would lead to overfitting.

#### Architecture

A 1D convolution with a window of 9 residues and 256 filters scans across the peptide (Fig 2B). The window width of 9 was chosen to match the length of the class II binding core: class II peptides bind in an extended conformation that projects from both ends of an open-ended groove [31, 32], with a central core of nine residues occupying the groove and variable flanking residues outside it [33].

Each position of the convolution therefore examines exactly one candidate binding register, that is, one nine-residue window that could be the core. The maximum is then taken per channel, independently, across all valid positions, so each of the 256 filters contributes its strongest response wherever in the peptide that occurs. The position of that maximum is discarded: no single register is selected and the model emits no predicted binding core. This representation is then passed through a three-layer prediction network (widths 512, 256, 128) with batch normalisation, dropout (*p* = 0.5), and a final output layer. The full trainable model has 3.25 million parameters on top of the frozen encoder. In practical terms, the model learns which nine-residue patterns distinguish eluted ligands, without being told where in the peptide they occur.

#### Training

Models were trained with AdamW (learning rate 1 *×* 10*^−^*^3^, weight decay 1 *×* 10*^−^*^4^, cosine learning rate schedule), batch size 256, for up to 60 epochs with early stopping after 15 epochs without improvement. To handle the class imbalance, positives and unlabelled examples were drawn with inverse-frequency weights, so that each draw was a positive with probability one half. Sampling was with replacement, with one epoch defined as one pass over the training split. Each term in the loss is averaged over the peptides of its own class within the batch, so the balance between positives and unlabelled is set by *π* rather than by how the sampling happened to fall. We trained five model instances with different random seeds. Results from the five training runs were combined by averaging their per-peptide logits. Logits are used rather than sigmoid probabilities because the sigmoid saturates at the top of the range, precisely where the ranking matters, collapsing distinctions the logit preserves.

#### Score and operating threshold

The final presentation score for each unique peptide is the mean logit across the five models. We call a peptide “presentable” at a mean logit *≥* 20. This value was chosen empirically to yield approximately 5% positive rate on the held-out partition while maintaining a precision of over 97% among the top 1% of scored peptides. It was fixed once on the validation set and applied without further adjustment to all downstream analyses. The threshold is deliberately strict: we accept lower sensitivity in exchange for higher confidence in the candidates taken forward, which is the appropriate trade-off when experimental follow-up capacity is limited.

### Allotype-resolved model

The third model separates DQ2.5 from DQ8 by conditioning on the 34 residues that line the binding groove. Unlike the other two it takes an allotype as part of its input, and it is applied only to peptides the presentation model has already called presentable.

#### Rationale for a separate model

Peptides scoring above the presentation threshold were carried forward for allotype-resolved ranking. The presentation model predicts whether a peptide is likely to be displayed by HLA-DQ, but does not distinguish between allotypes DQ2.5 and DQ8. Since experimental follow-up tests peptides against one allotype at a time, we trained a separate model that takes the specific DQA1–DQB1 locus pair into account when scoring a peptide. The model was trained on two grooves, those of DQ2.5 and DQ8. Groove sequences were encoded for 41 DQA1–DQB1 pairs, each from the residues at those same 34 positions, but only these two appear in the training data.

#### Training data

We assembled 39,431 rows covering 28,513 distinct peptides from SysteMHC Atlas v2 and IEDB: 11,730 observed-ligand rows, 10,106 rows from other HLA-DQ allotypes, and 17,595 generated unlabelled peptides from the same source proteins. Of the observed positives, 4,926 are DQ2.5-only, 5,180 DQ8-only and 812 were eluted on both, the last contributing two rows each. Including ligands from other allotypes is important: a peptide eluted on one allotype and not another is the only contrast that separates DQ2.5 from DQ8, and without such comparisons the model learns general class II binding rather than the finer distinction. Because non-detection does not establish non-binding, these rows enter the objective as unlabelled rather than negative. Data were split into 28,775 training, 3,486 validation and 7,170 test rows. The split was made on a union key that merges any pair of peptides sharing a 9-mer core or a source protein, so no protein straddles two splits. Of the groove build’s positives, 37.85% of the DQ2.5 cases (2,587 of 6,835) and 23.04% of the DQ8 cases (1,759 of 7,634) carry a SysteMHC allele attribution that is itself predicted rather than measured. (Table 1) Each peptide was presented to the model twice, once paired with DQ2.5 and once with DQ8 (labelled positive only for the allotype on which it was observed, and unlabelled for the other). Unlabelled pairs outnumbered positives by more than ten to one and were subsampled to three per positive at each epoch.

**Table 1.**
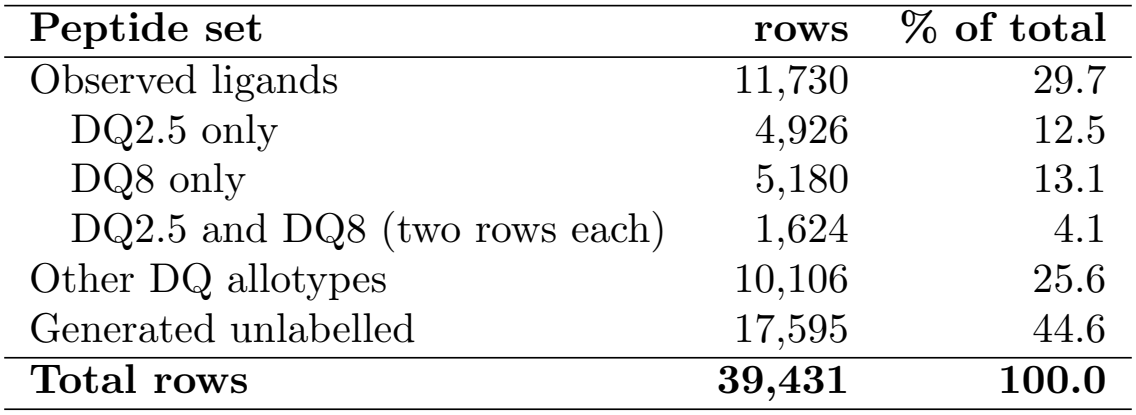
Training data for the allotype-resolved model. 39,431 rows covering 28,513 distinct peptides. Rows are not mutually exclusive across the two disease allotypes: a peptide eluted on both contributes one row for each, so the marginal totals are 5,738 for DQ2.5 and 5,992 for DQ8. Unlabelled peptides are not confirmed non-binders, but an unlabelled mixture of unknown composition.

#### Architecture

We represent each DQA1–DQB1 pair by the 34 amino acid positions that physically line the peptide-binding groove (Fig 2C). This way, allotypes with similar binding pockets are close together in the model’s input space, so data from related allotypes can inform predictions for one another. Of the 73 allotype pairs in the dataset, 52 have distinct groove sequences. DQ2.5 and DQ8 differ at 11 of the 34 positions.

The model takes two inputs: the peptide, processed by the same convolutional encoder from the presentation model (fine-tuned here rather than frozen), and the groove sequence, compressed through a small two-layer network. The groove itself is encoded with ESM-2, mean-pooled over the 34 groove-lining residues to a 1,280-dimensional vector, then standardised by a single mean and a single standard deviation computed across all 41 grooves in the vocabulary rather than per dimension, so that z-scoring over the two training grooves alone cannot flatten the chemistry the encoder supplies. Position 7 is an X in 16 of the 41 grooves and is carried as ESM-2’s own X token (id 24) rather than imputed. The groove vector is concatenated to each register before pooling, a shared head scores every register, and a log-sum-exp combines those scores into a single score for the peptide. No register is selected. Training used AdamW (learning rate 3 *×* 10*^−^*^4^, weight decay 1 *×* 10*^−^*^4^, cosine annealing over 30 epochs, batch size 512, gradient norms clipped at 5.0 and dropout 0.3), keeping the best checkpoint based on the paired validation score. We used a two-source non-negative PU objective (Equation 3) with both priors fixed, *π*_gen_ = 0.05 for generated unlabelled peptides and *π*_oth_ = 0.2 for ligands of other allotypes. Unlabelled peptides and ligands from other allotypes were both left unlabelled. Each allotype carries its own cutoff, set as a ligand-length-weighted quantile of the score distribution over a 130,000-window proteome background of 10,000 windows at each length from 13 to 25. At the three quantiles used, q0.950, q0.975 and q0.990, the DQ2.5 cutoffs are 0.058, 0.827 and 1.647 and the DQ8 cutoffs 0.026, 0.914 and 1.848. Where neither score exceeds its own cutoff we record NEITHER. Thus the model only considers the two grooves and cannot assess binding to a third allotype.

### Catalogue screening and candidate definition

#### Gut microbiome catalogue

The gut microbiome protein catalogue UHGP-100 (MGnify UHGG v2.0.2) was used for screening: 95,303,635 representative protein sequences from 289,232 genomes clustered at 100% sequence identity, covering 24 phyla, 1,031 genera and 4,744 species-level genome clusters. 1,300 of those clusters (27.4%) have no named species. Of these genomes, 96.2% are metagenome-assembled and have never been cultured. This near-complete absence of cultured isolates means that conventional HLA-DQ elution experiments - which require a pure protein source - cannot be performed on the vast majority of the gut microbiome.

#### Tiling

Every protein was tiled into overlapping 15-mer windows at a step of three residues: a 15-mer spans all seven possible 9-residue binding registers, and a step of three guarantees that every possible 9-residue binding core appears in at least one window in at least one register. This gave 11,714,200,442 windows.

#### Human 9-mer index

Each presentable peptide was searched against an index of every 9-mer in the reviewed human proteome [34] (20,431 proteins, 10,409,261 distinct 9-mers over 11,254,673 occurrences). The 9-mer common to both sequences is the shared core. It is not the binding core, which is the stretch the presentation model places in the groove. A presentable peptide carrying a shared core is a hit. All seven 9-mer registers of each peptide were tested and every match was retained. Counts are therefore reported in two units throughout: peptides, and the matches they carry.

#### Composition-matched null model

Exact 9-mer matching is dominated by amino-acid composition, and the peptide set entering the scan is compositionally biased because the presentation model selected it. A null drawn from random or catalogue-background sequence would therefore differ from the candidates in composition, and the comparison would measure that difference. We instead permuted each peptide’s own residues and scanned the permuted sequence in the same pass under the same rule, over three replicates. This holds length and composition exactly fixed and destroys only residue order.

#### Candidate definition

For each hit, the human 15-mer window centred on the matched shared core was extracted, and presentability was scored with the same five-seed ensemble used on the microbial side, and called presentable at the same mean-logit threshold of 20.

A hit whose human window is itself presentable is a mimicry-candidate. A candidate is a peptide; because one peptide may carry several matching registers, every candidate count is reported with its match count alongside. Candidates are the set carried through the rest of this work. The null hits were taken through this step in the same way: each had its human window extracted and scored with the same ensemble at the same threshold. The two sets are not equivalent on the microbial side. An observed peptide is presentable by definition, that is how it entered the scan, whereas a permuted string is scored fresh and may fall below the threshold. Counting only peptides presentable on both sides would therefore credit the observed set for a property it was selected for. We compare the two sets on the human side alone, where neither was pre-selected.

### Implementation

All analyses were implemented in Python 3.9. The presentation and allotype-resolved models were built in PyTorch 2.5.1 (CUDA 12.1) and the processing-stage classifier in scikit-learn 1.6.1; peptide embeddings were produced with the HuggingFace ‘transformers’ library (4.46.0). Numerical work used NumPy 2.0.2, pandas 2.3.3 and SciPy 1.13.1, and figures were drawn with Matplotlib 3.9.4.

Computation was performed on the Dutch national supercomputer Snellius (SURF). CPU work ran on AMD Rome nodes using up to 64 cores and 200 GB of memory per job; model training and inference ran on NVIDIA A100 nodes with one GPU, 18 CPU cores and 120 GB per job. Screening the catalogue required approximately 40 GPU-hours, and the downstream analyses a further 413 CPU-hours and 8.3 GPU-hours. These figures are estimates, derived from the number of windows scored and a nominal per-peptide throughput, rather than wall-clock measurements from job accounting.

All model seeds and data splits were generated from fixed random seeds, and the trained weights are released with the code so that the reported scores can be reproduced without retraining.

Claude (Anthropic) was used to assist with debugging analysis scripts and with manuscript preparation, including reference formatting and copy-editing. All code and resulting outputs were independently verified by the authors, and the full code is released as described in the data availability statement. The authors reviewed and edited all AI-assisted content and take full responsibility for the final publication.

## Results

We report the performance of the three MIMIQ models first, each tested against held-out data, and then the screen itself: MIMIQ applied to the full gut catalogue, reduced to a candidate set, and the host targets, classified by tolerance status. We close with the comparison between the two allotype labellers and the prioritised peptide shortlist.

### Processing model performance

The processing model sits at the front of MIMIQ, so whatever it discards is lost to every stage after it. Because the model is deployed as a coarse filter over hundreds of millions of windows, we evaluated it the same way it is used: by measuring how many known ligands it retains above a score threshold. Holding out 300 source proteins, we enumerated all 13–25 residue windows in all source proteins, flagged those matching known eluted ligands, scored every window, and computed recall at various threshold levels. Known ligands constituted only 0.024% of windows, so recall is reported alongside the fraction of retained windows. The deployed model achieved a held-out ROC-AUC of 0.887. To check that the model captures biology rather than an artefact, we examined the residue composition of high-scoring windows at each position flanking the two cleavage sites (Fig 3A). Despite receiving no explicit information about protease biochemistry, the model recovered residue preferences consistent with proteolysis by the endosomal-lysosomal cysteine proteases that generate class II ligands [35]. Proline was essentially absent immediately C-terminal to both cleavage sites, at frequencies of 3.5 *×* 10*^−^*^5^ and 4.3 *×* 10*^−^*^5^ against a 3.7% background, consistent with the restriction that proline imposes on proteolysis, which leaves bonds adjacent to it to a small set of dedicated prolyl-specific peptidases [36]; one position further inside the peptide, where the same restriction instead protects the terminus, it was instead enriched, 5.7-fold at P2*^′^* of the N-terminal cut and 3.3-fold at P2 of the C-terminal cut. Lysine and arginine were enriched 3.6-fold and 2.5-fold at the C-terminal P1 position, and asparagine 2.8-fold at the N-terminal P1 position, the latter consistent with cleavage C-terminal to asparagine by the asparaginyl endopeptidase shown to process a microbial antigen for class II presentation [37].

**Fig 3.**
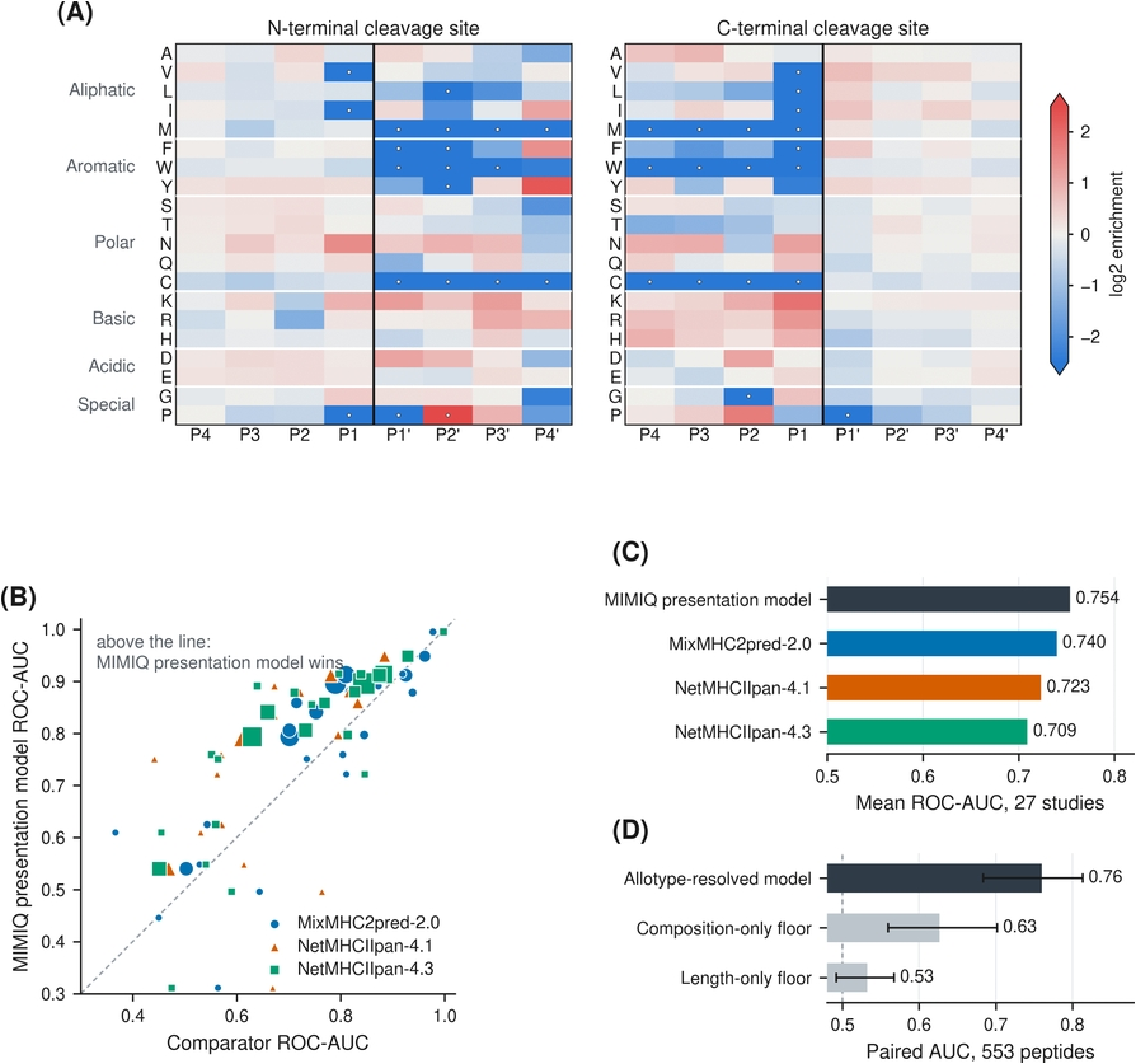
Validation of the three models. (A) Cleavage-site residue preferences learned by the processing model. Residues are grouped by chemical class. Colour denotes the log2 ratio of each residue’s frequency at that position among the top 0.1% of scoring windows to its frequency in a random 0.2% background sample (10*^−^*^6^ pseudocount). The vertical line marks the scissile bond, with cleavage between P1 and P1*^′^*. Values are clipped to *±*2.5 for display; cells marked with a dot fall outside that range, so their magnitude is not shown. (B) Per-study ROC-AUC for the presentation model against each comparator on the same 27 studies. Each point is one study, point area is proportional to the number of peptides it contains, and the dashed diagonal marks equal performance. (C) Mean ROC-AUC across the 27 studies, unweighted, so that each study contributes equally as in the paired tests. NetMHCIIpan predictions use all eight benchmarked allotypes. (D) Paired within-peptide AUC for the allotype-resolved model on 553 held-out peptides, with its composition-only and length-only floors. Bars are 95% confidence intervals clustered over 293 nine-mer families.

#### Filter threshold

Since the model is trained on mass-spectrometry eluted DR and DP ligands but used upstream of a DQ model, we first checked that it does not inadvertently discard DQ-binding peptides. Recall was measured separately on held-out DR/DP ligands and on HLA-DQ ligands drawn from SysteMHC Atlas v2.0 allotypes held entirely out of processing model training, and the two were compared at a single absolute score threshold. A percentile cut taken within each set would not be like-for-like, since the same percentile falls at a different absolute score in each row. DQ recall ran 12–23% below DR/DP across the range (Table 2): the filter is modestly DR/DP-biased and close to locus-neutral.

**Table 2.** Recall on the training loci DR/DP against the held-out locus DQ, at one absolute score threshold over 29,822 shared negatives. DQ recall runs 12–23% below DR/DP.

| **Cut** | **DR/DP** | **DQ clean** | **DQ leaked** | **ratio** |
|  | *n=50,669* | *n=9,047* |  |  |
|---|---|---|---|---|
| 1% | 0.18 | 0.15 | 0.15 | 0.81 |
| 5% | 0.45 | 0.35 | 0.35 | 0.77 |
| 10% | 0.63 | 0.48 | 0.48 | 0.76 |
| 25% | 0.86 | 0.68 | 0.68 | 0.78 |
| 50% | 0.97 | 0.86 | 0.86 | 0.88 |

We then chose the threshold by weighing recall against computational cost for the full catalogue screen (Table 3). Recall rises steeply up to the 5% threshold and then levels off: going from 1% to 5% gains 17.7 percentage points for recall at 5*×* the cost, whereas the next step (5% to 10%) gains only 8.3 points at 2*×* the cost. The GPU-hours column shows the cost of scoring the retained windows at stage two; at the 5% cut this amounts to 93 GPU-hours, compared to 187 at 10% and 932 at 50%, so compute cost limits how deep the filter can be set. We retained the top 5% of windows (score threshold 0.92), giving 586 million windows, an estimated 31.3% recall of known DQ ligands, with a 6.3-fold enrichment over the background rate.

**Table 3.**
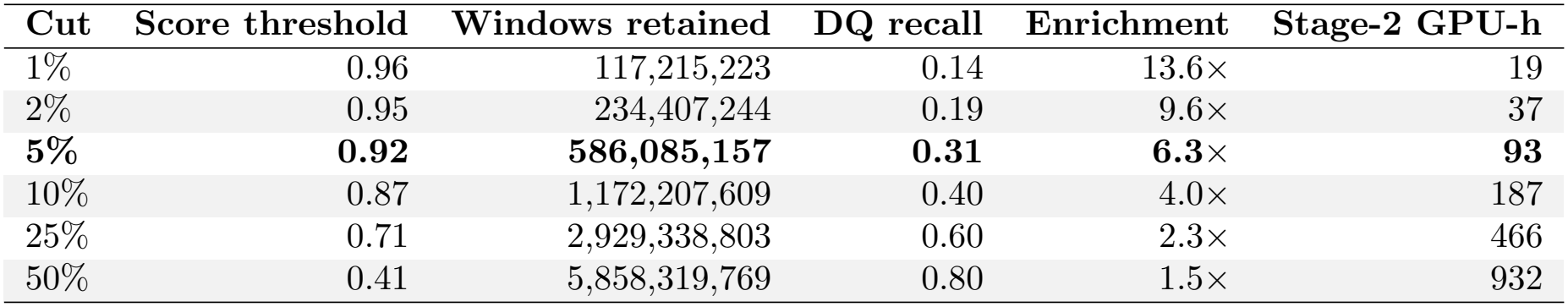
Recall and cost at each candidate filter threshold.

| **Cut** | **Score threshold** | **Windows retained** | **DQ recall** | **Enrichment** | **Stage-2 GPU-h** |
|---|---|---|---|---|---|
| 1% | 0.96 | 117,215,223 | 0.14 | 13.6× | 19 |
| 2% | 0.95 | 234,407,244 | 0.19 | 9.6× | 37 |
| **5%** | **0.92** | **586,085,157** | **0.31** | **6.3**× | **93** |
| 10% | 0.87 | 1,172,207,609 | 0.40 | 4.0× | 187 |
| 25% | 0.71 | 2,929,338,803 | 0.60 | 2.3× | 466 |
| 50% | 0.41 | 5,858,319,769 | 0.80 | 1.5× | 932 |

### Presentation model performance

#### Held-out performance

We first asked how well the presentation model separates ligands from unlabelled peptides it was never shown. Performance was measured on the protein-grouped held-out partition, both on all peptides and on a length-matched subset (since peptide length alone separates ligands from random windows at ROC-AUC 0.74, using unmatched unlabelled peptides would inflate apparent performance).

The deployed scorer is the mean-logit ensemble of the five seeds, not any single seed and not their mean. It reached ROC-AUC 0.96 and PR-AUC 0.84 over all lengths, and mean precision among the top 1% of scored peptides 0.98 (*±*0.01); on the length-matched subset mean ROC-AUC is 0.94, with PR-AUC 0.90, for the deployed ensemble. The screen scores only 15-mer windows, so 0.94 describes the conditions the model operates under in deployment; it is not a subgroup selected after the fact. The two-point gap confirmed that discrimination comes from sequence content rather than length, and the seed-to-seed spread was small enough that the ensemble is not carried by any one run. As an independent positive control we ran 92 experimentally confirmed bacterial class II epitopes through MIMIQ: 49 survived tiling, 24 passed the processing filter and 17 the presentation threshold, a conditional retention of 24/49 and then 17/24, or 9.8-fold and 7.0-fold over the corresponding background rates.

#### Comparison to existing tools

We compared our model to NetMHCIIpan-4.1 [38, 39], NetMHCIIpan-4.3 [15] and MixMHC2pred-2.0 [16] on 27 HLA-DQ elution studies from IEDB [40], none of them used in training: the studies contributing at least 30 peptides with both classes present. Unlabelled peptides were regenerated fresh for each study so all methods would face the same discrimination task. Performance was compared study by study using a paired Wilcoxon signed-rank test on the per-study ROC-AUCs (S2 Table) and a binomial sign test on the number of studies won. Our model outperformed both versions of NetMHCIIpan on the majority of studies; 21 of 27 against NetMHCIIpan-4.1 (sign test *p* = 0.006, Wilcoxon *p* = 0.069) and 20 of 27 against NetMHCIIpan-4.3 (*p* = 0.019, Wilcoxon *p* = 0.046); tied with MixMHC2pred-2.0 (16 of 27, *p* = 0.44), and achieved the highest mean ROC-AUC (Fig 3B and C; S3 Table), suggesting it generalises to HLA-DQ data it has not seen. The advantage was larger on larger studies (Spearman *ρ* = 0.49 against MixMHC2pred-2.0, *p* = 0.009) and reversed on the twelve studies with fewer than 100 peptides, where per-study ROC-AUC is poorly estimated.

### Allotype discrimination

To verify that the model distinguishes DQ2.5 from DQ8, rather than just recognising class II binders in general, we used a paired within-peptide test. Each held-out peptide observed on exactly one allotype was scored under both, and we measured whether DQ2.5-only peptides scored higher under DQ2.5 than under DQ8, and vice versa. Because both scores come from the same peptide, any contribution from general binding cancels out, and a model with no allotype discrimination scores 0.50. Peptides observed on both allotypes were excluded as uninformative. The evaluation set was withheld entirely rather than split: all 3,381 measured peptides were removed from every training frame, binders included, at a cost of 319 positives. The 70/10/20 train/validation/test split applies only to the training data, and divides it by union family, so peptides sharing a nine-residue substring or a source protein are never separated. Its labels are measured binding affinity on the 1 *−* log_50_ *k* scale, with non-binders defined at 500 nM. Because the difference is taken within each peptide, the paired design neutralises protein-level and unlabelled-set leakage.

The groove-conditioned model achieved a paired AUC of 0.76 (95% CI 0.68–0.81) on 553 held-out peptides, 402 observed only on DQ2.5 and 151 only on DQ8, spanning 293 nine-mer families (Fig 3D). Intervals are clustered over those families rather than over peptides. Two floors bound the result. A logistic regression on amino-acid composition alone, fitted out of fold over the same nine-mer families, reached 0.63 (95% CI 0.56–0.70) and a length-only floor 0.53, so the margin over composition was +0.13 (95% CI +0.04 to +0.21, cluster bootstrap p = 0.004) and over length alone +0.23. The composition floor’s value depends on how those families fall across folds: 247 of them are singletons while one holds 91 peptides, so across 200 relabellings of the same partition the floor spans 0.51 to 0.64 (sd 0.03). Because the model’s own paired AUC is computed without cross-validation and is therefore fold-independent, the margin carries the same uncertainty, and we treat differences of less than about 0.05 AUC against either floor as unresolved. The floor also depends on how composition is represented: amino-acid fractions are compositional and therefore collinear with the intercept, and under an isometric log-ratio treatment of the same features the floor rises to 0.70 and the margin falls to +0.06 (95% CI *−*0.02 to +0.14, p = 0.10), which this test cannot resolve. The uneven family sizes are why: the effective size of this test is approximately 26 families. MixMHC2pred-2.0.2 reached paired AUC of 0.77 on the same peptides. The difference was *−*0.0117 (95% CI *−*0.055 to +0.036, p = 0.638): the two were indistinguishable on this test. MixMHC2pred’s training data is not available to us, so 0.77 is an upper bound on its performance here and the comparison is conservative. Under the same treatment MixMHC2pred-2.0.2 sits a comparable distance above the composition floor.

### Screening the catalogue

#### From catalogue to presentable peptides

We applied MIMIQ to the full UHGP-100 catalogue, whose 95,303,635 protein sequences tiled into 11,714,200,442 fifteen-residue windows. Filtering the windows with the antigen processing model and retaining the top 5% yielded 586,085,157 windows, which deduplicated to 89,691,119 unique peptides. Scoring these with the five-seed HLA-DQ presentation ensemble model and applying the operating threshold of a mean logit of 20 gave 9,079,232 peptides (10.12% of the scored peptides), which we refer to as HLA-DQ presentable (Table 4).

**Table 4.** Stages of the screen, from the catalogue to the candidate set. Counts retained at each stage, with the operation applied between them. The final row counts microbial peptides; these carry 2,130 distinct peptide–match pairs.

| **Stage** | **Count** |
|---|---|
| UHGP-100 protein sequences | 95,303,635 |
| 15-residue windows, exhaustively tiled | 11,714,200,442 |
| Retained by the processing model (top 5%) | 586,085,157 |
| Unique peptides after deduplication | 89,691,119 |
| DQ-presentable (mean logit ≥ 20) | 9,079,232 |
| Carrying an exact human 9-mer match | 13,511 |
| After removing low-complexity hits | 11,547 |
| Human window also DQ-presentable: candidate set | 1,787 |

Because both stages are deliberately stringent – the processing filter discards 95% of windows, and the presentation threshold retains roughly a quarter of known ligands – this set is a conservative subset of the DQ-presentable gut peptidome rather than an estimate of its full extent.

### Shared 9-mers and the mimicry candidate set

Having reduced the catalogue to peptides the allotype would display, we asked how many of them shared a nine-residue stretch with a human protein, and whether more peptides share one than amino-acid composition alone would produce. Of 9,079,232 presentable peptides scanned, 13,511 (0.15%) carried an exact human 9-mer match, against 6,247 expected under the composition-matched null: an enrichment of 2.16-fold. The hits spanned 4,684 distinct human proteins through 7,672 distinct shared cores. Nearly half the observed matches were expected by chance, so the enrichment is a property of the set rather than evidence about any individual pair.

A shared 9-mer in a human region that is never processed and presented cannot reach a T cell. The human window centered on each shared core was therefore scored on the same terms as the microbial side, after removing low-complexity hits from both sets: 11,547 observed hits remained against 5,288 null hits. Low complexity is defined as a maximum homopolymer run above 3. We also tested a Shannon entropy floor and rejected it: 6,639 of the 13,511 hits fell below 3.0 bits, and a known epitope sat at 2.33, so the floor would discard real ligands.

Of the 11,547 microbial DQ-presentable peptides carrying an exact human 9-mer match, 1,787 peptides carrying 2,130 matches matched a human window that is itself DQ-presentable (15.48%) against 7% of the null matches: a 2.21-fold effect in peptides and 1.95-fold in matches (Fisher exact p = 1.7 *×* 10*^−^*^33^). These 1,787 microbial peptides and their 2,130 human matches are the candidate set carried through the rest of this work (S1 Table). The matching rule does not explain the difference between the results for the experimental peptides vs the null: null windows are built the same way and contain a shared core under the identical rule, differing only in whether the peptide that produced the match was presentable or a permutation of one.

Peptides matching human 9-mers originated in 4,565 of 4,744 species-level genome clusters (96.2%) of the UHGG catalogue, spanning 23 phyla. Lineage was read from each carrying genome rather than from its species representative.

UHGP-100 collapses identical protein sequences and retains one representative genome per cluster, so a species with few sequenced genomes has less of its proteome represented in the catalogue and correspondingly fewer opportunities to contribute a candidate. Better-sequenced species are therefore not more likely to carry mimicry candidates, but more likely to have one detected.

For the same reason, frequency of presentable peptides was computed at species level, pooling representatives across all genomes of a species to reconstruct most of its pangenome (median 20,861 genes), restricted to the 1,415 species with at least ten sequenced genomes. Across 1,404 of those species in 13 phyla, mean frequency of presentable peptides per window, counting each occurrence rather than each unique sequence, ranged from 0.0059 in Cyanobacteria to 0.0043 in Desulfobacterota, although both are among the smallest phyla in the catalogue (23 and 11 species); the larger phyla fall within a narrow range, and the full range across individual species is only 1.9-fold. Phylum accounted for 12.1% of the variance between species; 87.9% lay within phyla.

### Tolerance status of candidate targets

Central tolerance purges T cells reactive to self-peptides displayed in the thymus, so a microbial peptide mimicking a thymus-expressed protein is mimicking something the repertoire has already been screened against. We therefore asked which potential mimicry peptides would not be displayed in the thymus. Human targets were classified from Human Protein Atlas consensus RNA [41, 42]. Consensus values are normalised transcript expression (nTPM): per-sample TPM rescaled so that protein-coding transcripts sum to one million, then normalised across samples to allow between-tissue comparison. Targets were classified as ubiquitous (detected at nTPM *≥* 1 in *≥* 80% of 51 tissues, i.e. at least 41), tissue-restricted (*≤* 30%, i.e. at most 15), thymus-expressed (thymus nTPM *≥* 1.0), and as a danger zone, tissue-restricted and not thymus-expressed. Of the 20,431 entries in the human proteome, 19,212 could be matched to an Atlas gene and so assigned an expression class; the remainder have no Atlas record and are excluded from every proportion below. We refer to these 19,212 proteins as the classified proteome.

Candidates skewed toward ubiquitous, thymus-expressed proteins. Of 790 candidate target proteins, 773 could be classified, and 104 of those fell in the danger zone; they are the targets of 185 candidate peptides. The danger-zone share fell at each stage of the screen: 22.3% of the classified proteome, 15.0% of hit target proteins, and 13.5% of candidate targets. Every other class in Table 5 followed the same order. Protein length confounds this comparison: longer proteins are hit far more often (median 633 against 384 residues), and are expressed in slightly more tissues. Against a length-matched sample of the classified proteome the expected danger-zone rate is 19.2% (95% interval 16.7–22.1%) rather than 22.3%, against 13.5% among candidates, so length accounts for roughly a third of the depletion and not the rest. Among the 2,130 matches carried by the candidate set, exactly one human protein carried a transglutaminase substrate motif wholly inside the shared nine-residue core (P06280, GLA), and it was not danger-zone. Because bulk thymic RNA under-reports AIRE-driven promiscuous expression in medullary thymic epithelium, the mechanism that displays tissue-restricted antigens, the danger-zone class is an upper bound.

**Table 5.** Tolerance classes of the mimicked human proteins, as percentages within each column. The first three rows divide each set by expression breadth and sum to 100%; thymus-expressed and danger zone cut across them. Danger zone is tissue-restricted and not thymus-expressed. Across thymus thresholds from 0.5 to 5.0 nTPM the danger-zone count among candidate targets ranges from 96 to 109.

| **expression class** | **classified proteome<br>(19,212)** | **hit target proteins<br>(4,238)** | **candidate targets<br>(773)** |
|---|---|---|---|
| ubiquitous (≥ 41 of 51 tissues) | 11,542 (60.1%) | 2,951 (69.6%) | 567 (73.4%) |
| intermediate (16–40 tissues) | 2,950 (15.4%) | 580 (13.7%) | 95 (12.3%) |
| tissue-restricted (≤ 15 tissues) | 4,720 (24.6%) | 707 (16.7%) | 111 (14.4%) |
| thymus-expressed | 12,773 (66.5%) | 3,118 (73.6%) | 598 (77.4%) |
| danger zone | 4,284 (22.3%) | 636 (15.0%) | 104 (13.5%) |

### Prioritised shortlist

The 1,787 candidates were ordered on two axes, each independent of the other and of the presentation score that produced the set. The first is allotype coherence: whether the groove-conditioned model assigns the same disease allotype to the bacterial peptide and to its human counterpart. The second is tolerance: whether the human target is tissue-restricted and not thymus-expressed, and so unlikely to have been screened against during central tolerance.

Of the 1,787 candidates, 185 matched a host protein in the danger zone. How many of those also carried an allotype call depended on where the cutoff sat: 122 at the loosest of the three, 45 at the strictest (Table 6). The two criteria are independent, which is what makes stacking them worthwhile. Danger-zone targets were no more frequent among peptides the model committed on (11.1%) than among those it abstained on (10.2%), so the allotype call was not re-filtering on tolerance. Requiring both cut the set to roughly the product of the two rates: 6.8% of candidates at the loosest cutoff and 2.5% at the strictest. Raising the cutoff only removed calls and never exchanged one allotype for the other, since both allotype calls’ thresholds rise together. The three sets are therefore nested by construction rather than as evidence of stability.

**Table 6.** Allotype call over all 1,787 candidates at three confidence cutoffs, with the number of danger-zone candidates carrying a call at each. The four classes partition the candidate set.

| **cutoff** | **DQ2.5 only** | **DQ8 only** | **both** | **neither** | **danger-zone with a call** |
|---|---|---|---|---|---|
| q0.950 | 422 | 690 | 158 | 517 | 122 of 185 |
| q0.975 | 334 | 431 | 28 | 994 | 85 of 185 |
| q0.990 | 199 | 208 | 1 | 1,379 | 45 of 185 |

## Discussion

MIMIQ scores a (meta-)proteome for processing, for HLA-DQ presentation and for allotype, and returns the pairs of presentable peptides from microbial and host proteins. The processing model reaches a held-out ROC-AUC of 0.89 and the presentation model 0.94, which is competitive with the best available class II predictors across 27 independent DQ elution studies. Applied to 95 million gut microbial proteins the screen returns 1,787 mimicry candidate peptides.

Of relevance to microbial molecular mimicry research, we find that shared sequence alone does not predict which matches could prime a response that turns on the host protein and therefore which are worth an assay. Earlier, Bremel and Homan found 65.3% of human five-residue receptor-contact motifs in both commensal and pathogen sets, and argued from that overlap that central tolerance cannot be what distinguishes self from non-self [13]. The MIMIQ screen reaches the same conclusion from a different measurement: requiring an exact nine-residue match and scoring both sides for presentation, 96.2% of species-level genome clusters in the UHGP catalogue still contribute at least one match. If almost every gut species yields a match, then knowing a match exists says almost nothing about whether that particular pair could trigger autoimmunity. Therefore, what narrows the space is whether both peptides can be presented, how far the shared stretch extends beyond the core is, and whether the host ever learned to tolerate the target.

Uniquely among the three models, the processing model cannot be tested against labels for the step it models, because there is no record of which windows are actually cut out of a protein. What can be checked is whether the processing model learned protease preferences it was never shown, and it did: proline was almost absent immediately after both cut sites and enriched one position further in, lysine and arginine were enriched at the C-terminal P1, and asparagine at the N-terminal P1. The processing model was trained on DR and DP eluted ligands as positives, which were cut out, bound a groove and detected by mass spectrometry. Only if all conditions are met, the peptides were labelled as positives, so the binding also plays a role in their selection. Since we used DR- and DP-binding peptides, the lower recall we report on DQ is likely because DQ is outside this training, not because the model is weak.

On the paired within-peptide task, where each peptide is scored under both allotypes so that general binding cancels out, the allotype model performed similar to MixMHC2pred-2.0.2, with a low sensitivity given suitable confidence requirements. While two models trained on different definitions of the groove disagreed on which peptides could bind (18 to 25% of candidates, depending on the confidence cutoff), they agreed on the allotype in 94 to 99% of the peptides both of them called. The output is therefore a confident label on a subset of candidates, not a classification of the whole set. The composition of those labels is a further caution. Peptides called DQ8 average 0.29 alanine, against 0.11 in the DQ8 eluted ligands the model was trained on, a 2.7-fold enrichment in what it calls relative to what it learned from. The labels should therefore be read as an ordering of candidates rather than as a description of the peptides an allotype binds.

Most candidates were removed from the shortlist, because the host target is expressed in most tissues and presented in the thymus. There are two explanations for this which cannot be disentangled based on the current data. Central tolerance may have shaped which resemblances persist, so that what is still shared is largely harmless. Or conserved housekeeping proteins may simply be both more likely to share sequence with bacteria and more likely to be expressed everywhere, in which case the pattern follows from which host proteins have bacterial relatives rather than from tolerance. Protein length, a third possible explanation, was controlled for above and accounts for only about a third of the depletion. Of note, the tolerance annotation is a way of ordering candidates, but should not be used to exclude their effect. Commensal orthologs of Ro60 have been shown to trigger autoimmunity in mice and to be recognised by patient T cells [43], and Ro60 is ubiquitous by the classification used above, detected in all 51 tissues with thymus expression at 7.7 nTPM. Ro60 would be removed by our annotation, but has been shown to be reactive, as central tolerance is incomplete.

A potential caveat is that the screen uses unmodified sequence throughout, both the presentation scores and the human 9-mer index. Transglutaminase 2 converts certain glutamines to glutamate, the change that makes gluten peptides bind DQ2.5, and a peptide that becomes presentable only after that change is invisible to the screen [44]. We measured how large that blind spot is. Among candidates the enzyme’s target motif occurs at 0.48 times what composition alone predicts, while a near-identical spacing the enzyme ignores occurs at 1.54 times, so the screen selects against it rather than merely missing it. Changing glutamine to glutamate in silico lifts 33,337 peptides above the threshold and drops 10,208 that were already above it.

Deamidation moves peptides both ways, so covering both states would require the union of the two runs rather than replacing one with another. Carried through MIMIQ it adds three candidates to the 1,787, none of them in the danger zone. While these figures describe how the model responds to the change, they are not evidence that transglutaminase 2 acts on these peptides in vivo.

The shortlist is what MIMIQ produces for experimental work, and tetramer staining and T-cell assays against the host counterpart would show whether any candidate is recognised. MIMIQ takes any source proteome and any host proteome, so it can also be pointed at a single organism, a particular cohort’s metagenome, or a proteome chosen for one disease, rather than at a whole catalogue. The three models are also released separately and can be used on their own: the processing model was trained with every DQ peptide excluded, so it carries no allotype information and can precede any class II predictor, and the DQ models can be applied to peptides a user already holds.

## Supporting information

**S1 Table. Mimicry candidate peptide pairs.** Every candidate with both sides scored, the human target and its tolerance classification.

**S2 Table. Per-study benchmark results.** Area under the ROC curve for each method across the 27 independent HLA-DQ elution studies.

**S3 Table. Summary benchmark comparison.** Mean and median AUC per method with sign-test and Wilcoxon p-values and the paired difference with its interval.

## Acknowledgments

We thank Stavros Makrodimitris for suggesting the positive-unlabelled learning approach, Alex Sánchez Cano for reading and commenting on the manuscript, and Larissa de Ruijter for help naming the released models. We are grateful to SURF for access to the Dutch national supercomputer Snellius, on which this work was carried out.

